# Benchmark doses and a diffusion-limited-growth account of low-level carbon monoxide effects on cardiac development in the chick embryo

**DOI:** 10.64898/2026.12.16.767570

**Authors:** Joshua Durrans, Filipa R. Matias, Alexander G. Fletcher, Mari Herigstad

## Abstract

Epidemiological studies link maternal exposure to low-level carbon monoxide (CO) with congenital heart defects, but human exposures are confounded and hard to isolate. A recent controlled study exposed chick embryos in *ovo* to low part-per-million CO and reported changes in cardiac morphology. We re-analyse those data to derive benchmark-dose points of departure, place the findings on an internal-dose footing, and develop a minimal mechanistic account of the remodelling. We fit Bayesian dose-response models to the individual-embryo endpoints using measured CO and, where the data allow, an egg-batch random effect, and translate ambient CO to embryonic carboxyhaemoglobin (COHb) through the standard steady-state relation. Ventricular wall and septal thickness increased along saturating curves and were the most responsive endpoints, with model-averaged benchmark doses of 4.0 and 7.5 ppm at a one-standard-deviation response, corresponding to an embryonic COHb roughly one to two percentage points above the endogenous baseline. These are, to our knowledge, the first -dose points of departure for a CO developmental cardiac endpoint. Heart weight showed a non-monotonic response modestly favoured over a monotonic decline, and the atrial wall a weak increase. A minimal diffusion-limited-growth model reproduces the wall-thickness plateau and predicts a transmural oxygen gradient at the highest exposures.

## INTRODUCTION

Carbon monoxide (CO) is a colourless, odourless gas that is lethal in large doses and is also produced endogenously, acting as a signalling molecule with roles in vascular tone and neurotransmission (Rose et al., 2017; Verma et al., 1993). The acute toxicity of high concentrations is clinically familiar, but far less is known about the consequences of chronic or intermittent exposure to the low concentrations most relevant to environmental and occupational settings (Bendell et al., 2020; Matias et al., 2024; Place et al., 2025). Such exposures are widespread, arising from ambient air pollution, tobacco smoke and incomplete combustion in the home and workplace (Penney et al., 2010), so that even modest effects on the developing heart could carry a substantial public-health burden.

The canonical mechanism of CO toxicity is the formation of carboxyhaemoglobin (COHb) and the consequent impairment of oxygen delivery, producing tissue hypoxia (Rose et al., 2017). At the cellular level this account is incomplete. CO binds the haem centres of many proteins beyond haemoglobin, notably cytochrome c oxidase, where it can inhibit respiration independently of oxygen delivery, induce reactive oxygen species, and stabilise hypoxia-inducible factor 1α (HIF-1α) to elicit a pseudo-hypoxic response (Almeida et al., 2015; Chin et al., 2007; Zuckerbraun et al., 2007).

These actions bear directly on development, since HIF-1α signalling is an established driver of cardiomyocyte growth (Chu et al., 2012), and CO may act at concentrations well below those that cause overt hypoxic injury. The developing embryo is particularly vulnerable, in part because foetal haemoglobin binds CO more avidly than adult haemoglobin. Under steady-state exposure the foetal COHb concentration settles above the maternal value, so that the conceptus carries a higher internal dose than the mother for a given exposure (Longo, 1977). More than half of pregnant women are likely to be exposed to CO in the home, with higher maternal CO levels associated with the presence of smokers and with socioeconomic factors (Place et al., 2025).

Epidemiological studies have repeatedly associated maternal exposure to ambient CO with congenital heart disease, and with ventricular septal defects in particular, at concentrations as low as around 1 ppm (Dadvand et al., 2011; Ritz et al., 2002; Zhang et al., 2016). The association is not universal, however, and is hard to interpret because ambient CO travels with other products of combustion (Chen et al., 2014). Isolating the contribution of CO therefore calls for controlled, single-agent exposure, which the chick embryo provides. It develops in *ovo* in a gaseous environment that can be set directly (Garner et al., 2026), its cardiac development is highly conserved, and by embryonic day 9 its four-chambered heart resembles the human heart more closely than those of other non-mammalian models (Vilches-Moure, 2019; Wittig and Münsterberg, 2016).

Using this model, Matias et al. (2024) exposed chick embryos to CO at nominal concentrations of 3, 9 and 18 ppm through the first nine days of development. They reported changes in cardiac morphology, including thickening of the ventricular wall, septum and atrial wall together with a reduction in heart weight that was not monotonic in dose and independent of embryo weight. These are striking findings at exposures close to ambient and guideline levels, but the original analysis leaves several questions open. Effects were assessed with one-tailed group comparisons against air, corrected for multiplicity, together with linear regression of the endpoints on the measured CO concentration. This established that CO alters cardiac morphology, but the group-wise tests discard information about the shape of the dose-response, the linear regression cannot capture saturation or non-monotonicity, and neither pools across the batch structure of the experiment. The subtle and potentially non-monotonic effects expected at low doses are therefore not well resolved. The analysis also stops at the external exposure, without relating the nominal gas concentration to the internal dose the embryo experiences, and it offers no mechanistic account of how that dose produces the observed remodelling.

Here we revisit these data (**Figure 1**). We fit the full dose-response for each endpoint and derive benchmark doses as points of departure. The Bayesian model fits a family of curve shapes, including saturating and non-monotonic forms where the data call for them, and propagates uncertainty throughout. Where the data allow, it uses the measured rather than the nominal CO concentration and pools information across egg batches, following a companion study of CO in human cells (Hird et al., 2026). Because authoritative assessments characterise CO developmental and cardiovascular effects with no-effect and lowest-effect levels rather than benchmark doses (ATSDR, 2012), these points of departure appear to be the first of their kind for a CO developmental cardiac endpoint.

**Figure 1.**
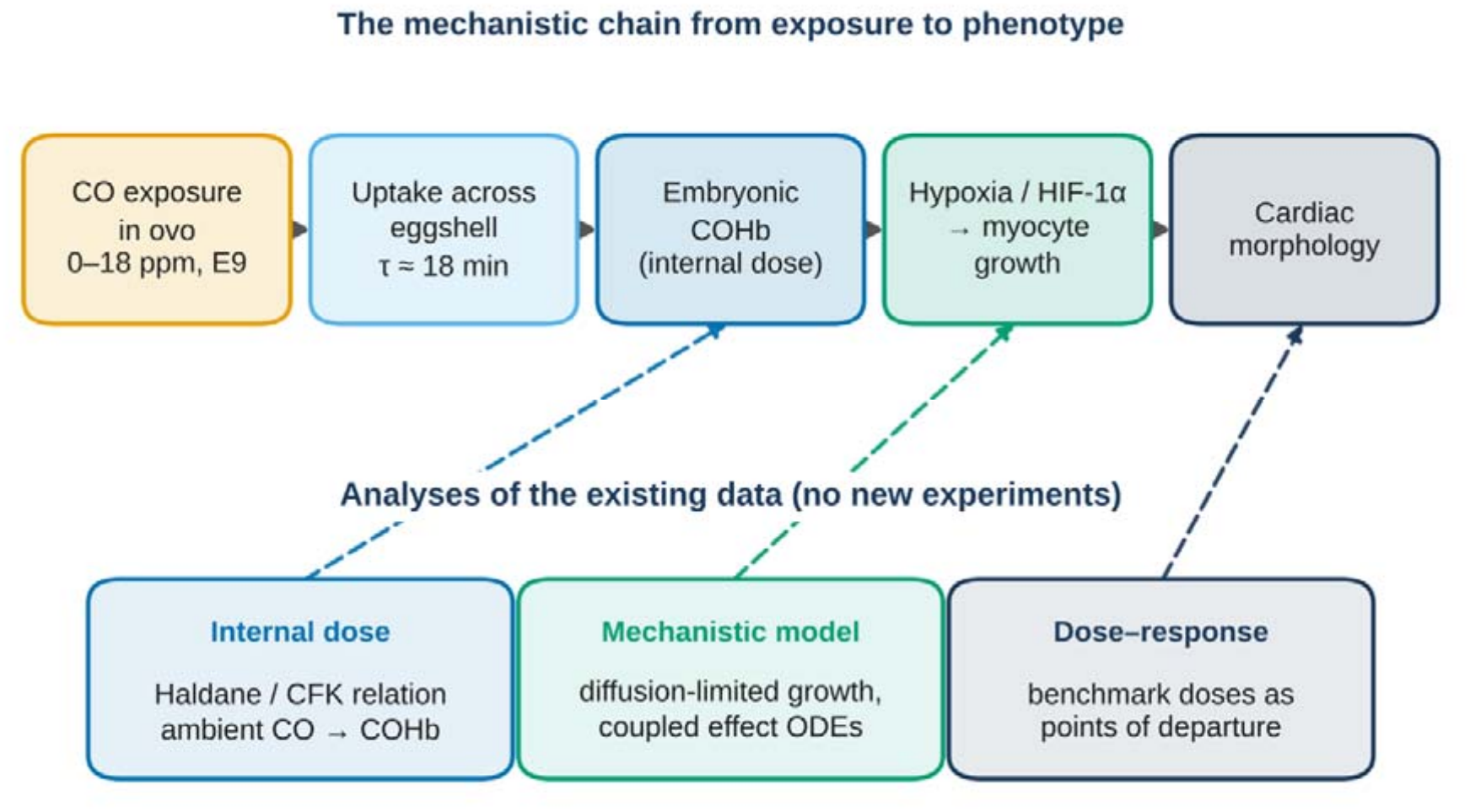
Overview of the re-analysis. Top: the chain linking external CO exposure to the observed cardiac phenotype, through uptake across the eggshell, the internal carboxyhaemoglobin (COHb) dose, and a hypoxia/HIF-1α signal that drives myocyte growth. Bottom: the three analyses applied to the existing data, namely the internal-dose mapping, the mechanistic model, and the hierarchical Bayesian dose-response that yields the benchmark doses (the exposure levels that mark the onset of effect), each linked to the stage of the chain it addresses. **Alt text:** a two-tier flow diagram; the upper tier is a left-to-right chain from CO exposure to cardiac morphology, and the lower tier shows three analysis boxes linked up to it.

We also translate ambient CO to embryonic COHb, the internal dose the field uses as its biomarker, through the established steady-state relation adapted to the egg, so that each point of departure reads in that biomarker. Our main contribution is mechanistic. We assemble a minimal, runnable exposure-to-effect model of the remodelling and show that a diffusion-limited-growth account reproduces the observed dose-response, which adds a mechanistic reading to the re-analysis and lays groundwork for a multiscale model of CO-perturbed cardiac morphogenesis.

## MATERIALS AND METHODS

### Experimental data

We re-analyse the individual-embryo measurements underlying Matias et al. (2024), in which fertilised eggs were incubated to embryonic day 9 under continuous exposure to air or to CO at nominal concentrations of 3, 9 and 18 ppm, delivered without breaching the shell (Garner et al., 2026). Chamber CO was measured periodically throughout incubation, so realised exposure is known and departs somewhat from the nominal target. The endpoints comprise gross morphology (egg and embryo weight, developmental stage, embryo, ankle and toe length), heart weight, and histological wall thicknesses for the ventricular wall, ventricular septum and atrial wall. Of these, we model the wall thicknesses and heart weight. The gross-morphology measures were largely unchanged by CO in the original study and we do not re-model them, using embryo weight only to express heart weight on a relative basis (**Supplementary Table S1**).

Exposure was organised into egg batches, each a biological repeat, and CO was measured for each batch-by-condition chamber, so that all embryos sharing a chamber share a common measured concentration. We therefore treat the measured CO as a chamber-level covariate and batch as a grouping factor, which lets the analysis separate the dose-response from batch-to-batch variation.

The data differ in structure across endpoints, which shapes the analysis. Ventricular wall thickness (n = 35) and heart weight (n = 40) are recorded per embryo with the measured chamber CO and egg batch (six batches). Septal (n = 17) and atrial-wall (n = 16) thicknesses were measured later on the same published material; each embryo value is the mean of three sections, each measured three times. These are individual-embryo values, but they are grouped by exposure, with no individual CO concentration or batch label, so they cannot be matched to the ventricular-wall embryos. Their groups are labelled by target setpoints (0, 1, 8 and 25 ppm) rather than the published nominal groups (3, 9 and 18 ppm). Realised exposure exceeded the lowest target and fell short of the two highest, so the setpoints match neither the nominal groups nor the measured concentrations. We therefore map the setpoints, in dose order, to the air, 3, 9 and 18 ppm groups and assign each its measured group-mean CO (0, 3.2, 7.5 and 17.6 ppm). This is more accurate than the targets and puts all endpoints on the same measured-CO scale.

Septum and atrial wall are modelled on this grouped dose without a batch term, and we attempt no within-heart analysis across endpoints. Because the exposure method and CO calculation were shared, the uncertainty in realised exposure should be similar across endpoints. However, dose is known only at group level for septum and atrial wall, so their benchmark doses carry wider uncertainty than the measured-dose ventricular-wall estimate. The benchmark doses are similar under the round nominal coding (0, 3, 9 and 18 ppm), so they do not depend on the exact group values.

### Hierarchical Bayesian dose-response model

In plain terms, we fit the whole dose-response curve for each endpoint at once, rather than comparing each exposure with the control one at a time, and we let the egg batches share statistical information so that estimates stay stable where data are limited. Every quantity is reported as a range of plausible values rather than a single number, and the models do not assume a straight-line trend, admitting a saturating rise for the wall and septum and, for heart weight, a response that falls and then recovers.

For each cardiac endpoint we model the measurement *y*_*ij*_ for embryo *i* in batch *j* as a saturating (*E*_*max*_) function of chamber CO concentration *c*_*ij*_, with a batch random intercept:

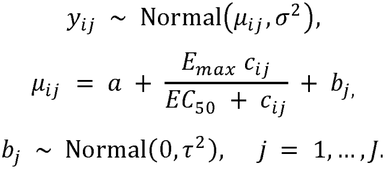

Here *a* is the control-level intercept, *E*_*max*_ the maximal change, *EC*_50_ the CO concentration at half-maximal effect, *b*_*j*_ the batch effect (partial pooling across the *J* batches), *σ* the residual and *τ* the between-batch standard deviation. Where a threshold-like shape is supported, we also fit a free Hill exponent *h*:

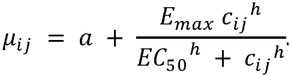

We fit a set of candidate shapes (linear, log-linear, *E*_*max*_ and Hill). The log-linear shape is evaluated as log(1 + c/c□) with c□ = 1 ppm, so that it remains defined at zero dose. We average over the shapes by pseudo-Bayesian model averaging (pseudo-BMA) weights, the normalised exponential of each shape’s leave-one-out predictive accuracy estimated by PSIS-LOO, computed without the Bayesian bootstrap correction (Vehtari et al., 2017; Yao et al., 2018). Because CO varied within nominal groups and was measured with error, we use the measured rather than the nominal CO. Time-resolved chamber logs were not available for this dataset, so each embryo enters at its measured chamber concentration and we fit no errors-in-variables layer. Where such logs exist, the measured concentration could be replaced by the time-averaged internal dose from the uptake model (see below) and an errors-in-variables layer added, in which the modelled dose is treated as a noisy measurement of a latent true dose: *c*_*ij*_ ∼ Normal 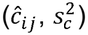. Priors are weakly informative: *a* centred on the control mean; *E*_*max*_, *σ, τ* half-normal; *EC*_50_ log-uniform over the observed dose range. For the septum and atrial wall, which carry no batch label and are recorded by exposure group (see the experimental data above), we fit the same candidate shapes without the batch term and on the measured group-mean CO.

We fit the models by Hamiltonian Monte Carlo with the No-U-Turn sampler in PyMC (Hoffman and Gelman, 2014; Abril-Pla et al., 2023), using non-centred parameterisations for the batch random effects: four chains of 1500 draws after 3000 tuning iterations at a target acceptance of 0.99. All fits converged (split-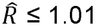, bulk and tail ESS > 1200, no divergent transitions). We assessed fit by posterior predictive checks and the Pareto-k̂ diagnostic of the importance-sampling step, which stayed below 0.7 for every endpoint except the septum, where the small sample and an influential control group pushed several fits above 0.7. We therefore read the septal weights and benchmark dose as approximate. We report posterior medians with 90% credible intervals throughout. An independent affine-invariant ensemble sampler (emcee; Goodman and Weare, 2010; Foreman-Mackey et al., 2013) reproduced the same weights and benchmark doses.

For heart weight, which the original study reported as non-monotonic in dose, we additionally compare a flat (null) model, a monotonic saturating decline, a flexible quadratic in log-dose, and a mechanistic competing-process model in which growth restriction and compensatory hypertrophy act in opposition:

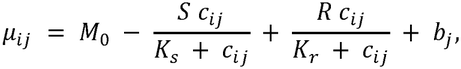

where *M*_0_ is the control heart weight, *S* and *K*_*s*_ the magnitude and half-saturation of the growth-restriction term, and *R* and *K*_*r*_ those of the compensatory-hypertrophy term, with *K*_*r*_ given an informative prior centred on the ventricular-wall *EC*_50_. We compare these models by PSIS-LOO and summarise the evidence for non-monotonicity by the posterior probability of a convex response with an interior minimum, together with the posterior of the minimising dose.

### Benchmark dose

A benchmark dose is the way modern toxicology reduces a whole dose-response curve to a single, comparable exposure figure. Rather than asking which exposure groups differ from the air control, we ask what concentration of CO shifts the endpoint by a defined small amount, and we read that concentration off the fitted curve together with its uncertainty. It is the quantitative successor to the older no-effect and lowest-effect levels (Crump, 1984), because it uses the shape of the whole curve rather than only the particular doses that happened to be tested.

We summarise each endpoint by a benchmark dose (BMD): the CO concentration at which the mean shifts from control by a benchmark response (BMR) *ρ*. We report both a one-standard-deviation and a relative BMR,

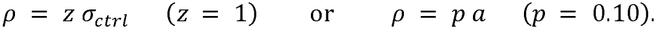

For the *E*_*max*_ mean this inverts in closed form,

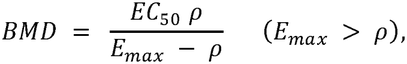

with analogous closed forms for the other shapes. Each is evaluated per posterior draw to give a BMD posterior; we report the median as the BMD, the 5th percentile as the lower bound (BMDL), the 95th percentile as the upper bound (BMDU), and a model-averaged BMD as the weighted mixture across shapes. This follows current benchmark-dose guidance for continuous endpoints (US EPA, 2012; EFSA, 2022). We take the model-averaged BMD as the point of departure for comparison across endpoints and report the BMDL as the conservative reference point, with the BMDU-to-BMDL ratio summarising the uncertainty around it (EFSA, 2022). We use the one-standard-deviation BMR, the usual default for continuous endpoints when no specific adverse change is defined, together with a 10% relative BMR for comparability. We do not adopt a 5% relative BMR because, for the thinly-measured septal and atrial endpoints, a 5% shift is small against the control variability and would give benchmark doses governed by that variability rather than by the dose-response.

### Internal dose: ambient CO to embryonic carboxyhaemoglobin

The CO concentration in the air around the egg is not the dose the embryo’s tissues actually receive. What matters biologically is how much of the embryo’s haemoglobin carries CO rather than oxygen, measured as the percentage of carboxyhaemoglobin (COHb), and how much CO reaches the tissues. This section converts the external air concentration into that internal COHb figure, the biomarker the CO field uses, so that each point of departure can be read in the same units as human exposure studies.

Because a continuous exposure over nine days is long relative to CO equilibration (the dynamic uptake model below), we relate chamber CO to steady-state embryonic COHb through the Haldane relation, in which the single embryo–adult difference is the arterialised oxygen tension 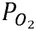:

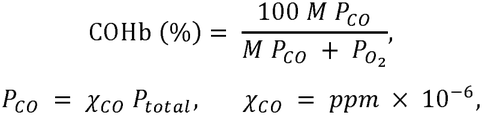

where *M* is the Haldane affinity constant. This is the standard internal-dose approach used in CO risk assessment, where the Coburn-Forster-Kane relation converts exposure to COHb (Coburn et al., 1965; ATSDR, 2012); the single adaptation here is the use of the embryonic rather than the adult oxygen tension (Wangensteen and Rahn, 1970). We compare embryonic (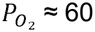mmHg) and adult (≈ 95 mmHg) COHb, add an endogenous baseline, and re-express each BMD in COHb units by mapping the dose axis through the relation above.

The Haldane constant *M* has not been measured for chick embryonic haemoglobin, so we treat it as uncertain. We bracket *M* over the range reported across vertebrates, about 135 to 250 (Delvau et al., 2019), and we vary the arterialised oxygen tension over the plausible embryonic range of 45 to 90 mmHg. Across this band the ventricular-wall benchmark dose maps to an exogenous carboxyhaemoglobin increment of about 0.5 to 1.7 percentage points, with a central estimate of 1.1, so the internal-dose translation is robust to the haemoglobin parameters even though the central *M* is a human value (**Figure S1**).

### Dynamic uptake model

A steady-state figure for COHb is only meaningful if CO reaches equilibrium inside the egg quickly relative to the nine-day exposure. This section builds a small dynamic model of how fast CO crosses the shell and loads onto haemoglobin. The model lets us check that the loading is fast and lets us convert a fluctuating chamber record into a single time-averaged internal dose.

To justify the steady-state assumption and to derive a time-averaged internal dose from time-resolved chamber logs, we model CO loading of the egg as a single well-mixed compartment. CO crosses the eggshell by diffusion, with conductance *G*_CO_, and binds embryonic haemoglobin, the dominant reversible store:

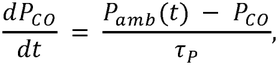

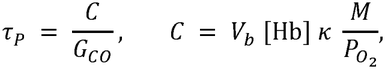

where *C* is the incremental Hb-bound CO store per unit *P*_*CO*_ in the low-COHb regime, *V*_*b*_ the blood volume, [Hb] the haemoglobin concentration, *P*_*amb*_(*t*) the ambient CO partial pressure in the chamber, and *κ* = 1.34 ml g^−1^, the Hüfner constant. We take *G*_CO_ equal to the measured oxygen conductance of the shell (Wangensteen and Rahn, 1970). The true CO conductance is larger by the molecular-weight factor for pore diffusion, about 1.07 since conductance scales as the inverse square root of molecular weight, and we do not apply this negligible correction. Shell gas conductance also rises over the second week of incubation, which would shorten the equilibration time further, so holding it constant is conservative for the steady-state argument. Because *τ*_*P*_ is short relative to the exposure and to the fluctuations in chamber CO, COHb tracks the instantaneous Haldane equilibrium and the endpoint depends on the time-averaged internal dose

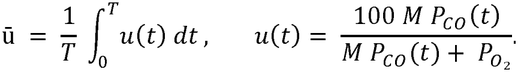

### Mechanistic effect model and coupled pipeline

The dose-response curves above capture the pattern in the data but say nothing about the biology that produces it. This section builds the simplest mechanistic chain that could generate that pattern, in which CO lowers oxygen, low oxygen raises a hypoxia signal, and that signal drives the wall to thicken. Linking these steps lets us read the fitted curve as the output of a mechanism rather than as a description, and gives the scaffold for the fuller model set out in the Discussion.

As groundwork for a mechanistic account of remodelling, we couple the front-end to a minimal effect model in which the internal dose drives a hypoxic-signalling variable *H* (a lumped proxy for the hypoxia–HIF axis implicated in cardiomyocyte hypertrophy), which in turn drives wall growth:

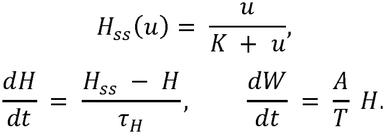

With fast signalling this reduces at the endpoint to an *E*_*max*_ curve in internal dose,

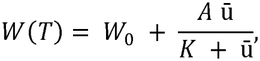

so the phenomenological dose-response above acquires a mechanistic reading: *EC*_50_ ≡ *K* is the internal dose at half-maximal hypoxic response, and an observed plateau reflects saturation of the signalling response rather than of exposure. The full pipeline integrates the coupled state (*P*_*CO*_,*H,W*) jointly, with front-end parameters fixed from physiology and (*K, A, W*_0_) calibrated to the endpoint means (**Table 1**).

**Table 1.** Front-end parameters are fixed from the literature, effect-side parameters are calibrated to the data, and the diffusion-limited-growth parameters are illustrative. Priors for the dose-response parameters are given in the Methods.

| **Symbol** | **Meaning** | **Value / prior** | **Source** |
|---|---|---|---|
| *G<sub>CO</sub>* | Eggshell CO conductance (taken equal to the oxygen conductance) | 14 ml day<sup>-1</sup> Torr<sup>-1</sup> | eggshell physics |
| *m<sub>egg</sub>* | Egg mass assumed for the conductance | 60 g | design |
| *V<sub>b</sub>* | Embryonic + extraembryonic blood volume (D9) | 0.5 ml (0.2–1.0) | literature |
| [Hb] | Haemoglobin concentration (D9) | 7 g dL<sup>-1</sup> (5–9) | literature |
| *κ* | Hüfner constant (CO/O□ binding) | 1.34 ml g<sup>-1</sup> | constant |
| *M* | Haldane affinity constant | 220 (135–250) | human |
| *P<sub>O2</sub>* | Arterialised oxygen tension (embryo / adult) | 60 (45–90) / 95 mmHg | literature |
| *P<sub>total</sub>* | Total pressure | 760 mmHg | constant |
| *C* | Hb-bound CO store per unit CO partial pressure | ≈ 0.17 ml Torr<sup>-1</sup> | derived |
| *u*<sub>0</sub> | Endogenous COHb | 0.8 pp | literature |
| *τ<sub>P</sub>* | Uptake time constant | ≈ 18 min (5–46) | derived |
| *K* | Internal-dose EC50 (≡ half-max HIF) | calibrated (≈ 1.2 pp) | fit to endpoints |
| *A* | Maximal wall thickening | calibrated (≈ 190 µm) | fit to endpoints |
| *W*<sub>0</sub> | Baseline wall thickness | calibrated (≈ 396 µm) | fit to endpoints |
| *τ<sub>H</sub>* | Signalling lag | 1.5 d (illustrative) | assumed |
| *T* | Incubation duration modelled | 9 d | design |
| *C<sub>l</sub>* | Luminal oxygen at the endocardium, control value | 1 (relative units) | illustrative |
| *C<sub>crit</sub>* | Core-oxygen viability threshold | 0.2 (relative units) | illustrative |
| *k* | Lumped Krogh coefficient, V/(2D) | 1.9×10□□ µm□<sup>2</sup> | illustrative |
| *β* | Fall in luminal oxygen per percentage point of COHb | 6% pp<sup>-1</sup> | illustrative |
| *W<sub>max</sub>* | Maximum sustainable wall thickness | ≈ 650 µm at zero CO | derived |

We present this effect-side model as an illustrative mechanistic hypothesis rather than a fitted result. It carries three parameters against four endpoint means, the hypoxic-signalling term *H* is a lumped stand-in for several pathways, and the response time τ_*H*_ is not constrained by the single-timepoint data. Its value is to make the mechanism explicit and to generate testable predictions, in particular the wall-thickness time course.

## RESULTS

### Data structure and consistency

Group-level summaries reproduced the published tables, confirming data integrity. Exposure was organised into six batches, and measured CO varied within nominal groups, motivating the continuous-dose treatment.

### Ventricular wall: dose-response and benchmark dose

We fitted linear, log-linear, *E*_*max*_ and Hill shapes to the individual ventricular-wall data with the batch random effect and combined them by PSIS-LOO weight (**Figure 2A**). The saturating, concave shapes carried almost all of the weight (log-linear 0.55, Hill 0.21, *E*_*max*_ 0.17), and the linear shape little (0.07), so the data favour a saturating low-dose rise over a linear trend. The model-averaged benchmark dose was 4.0 ppm on a one-standard-deviation response (BMDL 0.74, BMDU 19.0 ppm) and 1.7 ppm on a 10% response (BMDL 0.24 ppm) (**Figure 2B**). The BMDU-to-BMDL ratio of about 26 reflects wide uncertainty on this benchmark dose, as expected from four dose levels and a modest sample.

**Figure 2.**
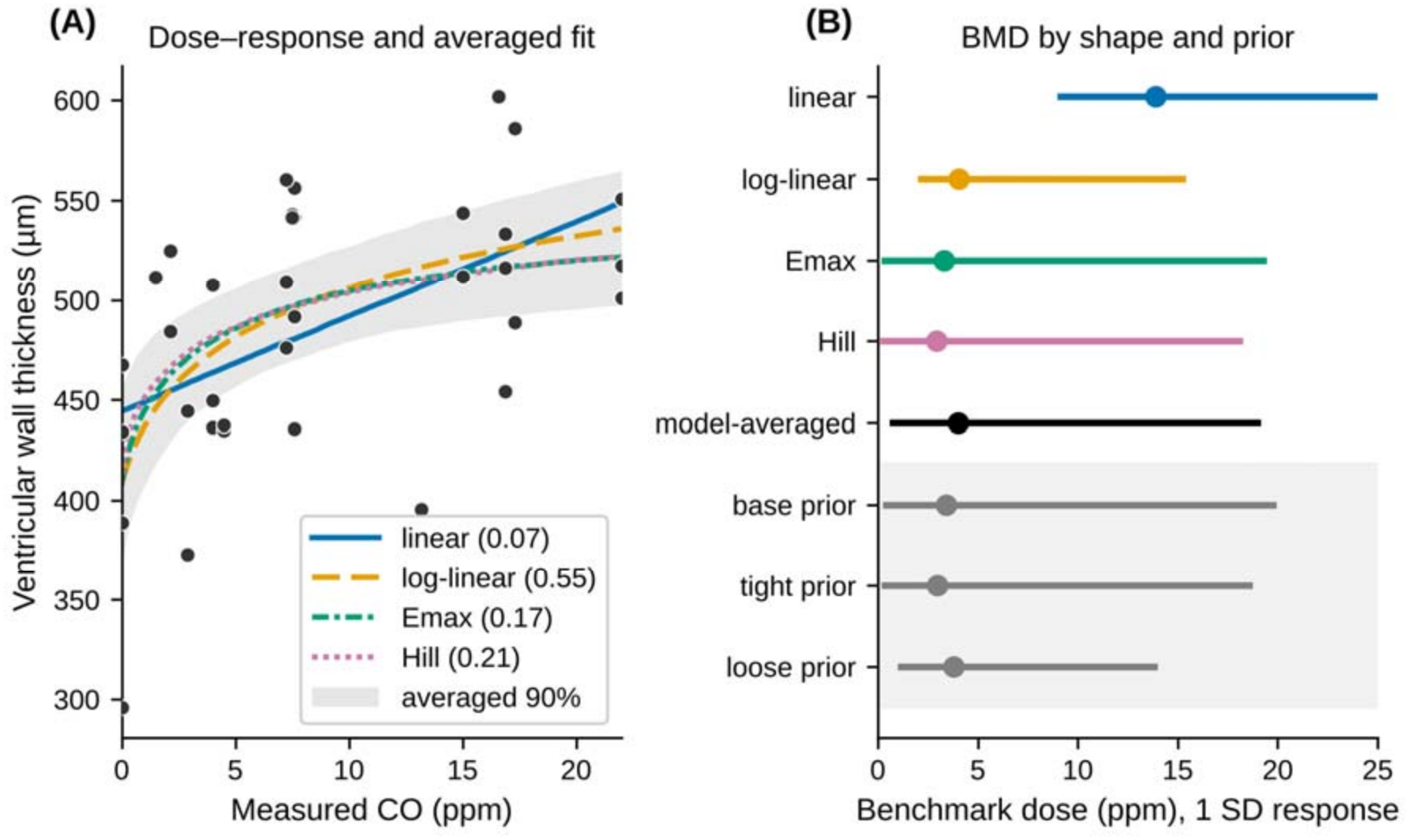
Ventricular wall thickness against measured CO. (A) Four candidate curve shapes fitted to the individual eggs, allowing for differences between egg batches. Colour and line style distinguish the shapes, and the number in parentheses is each shape’s share of the support from the data. The grey band is the combined fit across shapes, covering the central 90% of plausible values, and the points are individual eggs. (B) The benchmark dose for each shape, here the CO level that shifts wall thickness by one control standard deviation, combined across shapes (black) and recomputed under different prior assumptions (grey). Each point is the median estimate and the bar spans its 5th to 95th percentile. **Alt text:** left panel, saturating dose-response curves that rise then level with measured CO; right panel, a plot of benchmark-dose estimates clustered at low single-figure ppm across shapes and priors.

A prior-sensitivity check left the central estimate essentially unchanged across base, tight and loose priors (*E*_*max*_ BMD between 3.0 and 3.8 ppm); only the lower bound moved, from about 0.4 to 1.1 ppm. The low-concentration point of departure is therefore robust to both the dose-response shape and the prior, with the width of the upper tail the main shape-dependent feature.

### Septum and atrial wall

Septal thickness increased monotonically with CO, from 144 µm in air to 230 µm at the highest exposure (**Figure 3A**). As for the ventricular wall, saturating shapes carried most of the weight (log-linear 0.40, Hill 0.19, *E*_*max*_ 0.18) against 0.23 for the linear shape. The model-averaged benchmark dose was 7.5 ppm on a one-standard-deviation response (BMDL 2.5, BMDU 24 ppm), and 1.0 ppm on a 10% response (BMDL 0.34 ppm). The wide intervals follow from the small sample, the group-level dose, and a large between-embryo control standard deviation (144 ± 52 µm), which is the dispersion used for the one-standard-deviation benchmark response. The BMDU-to-BMDL ratio is about 10. Because the septum and ventricular wall now share the measured-CO scale, their points of departure are directly comparable. The ventricular-wall one-standard-deviation benchmark dose of 4.0 ppm sits below the septal value of 7.5 ppm, but the two intervals overlap broadly and the septal sample is small with a large control variance, so the data do not support a firm ordering of the two endpoints. This neither confirms nor overturns the original report, which identified the septum as the most sensitive endpoint.

**Figure 3.**
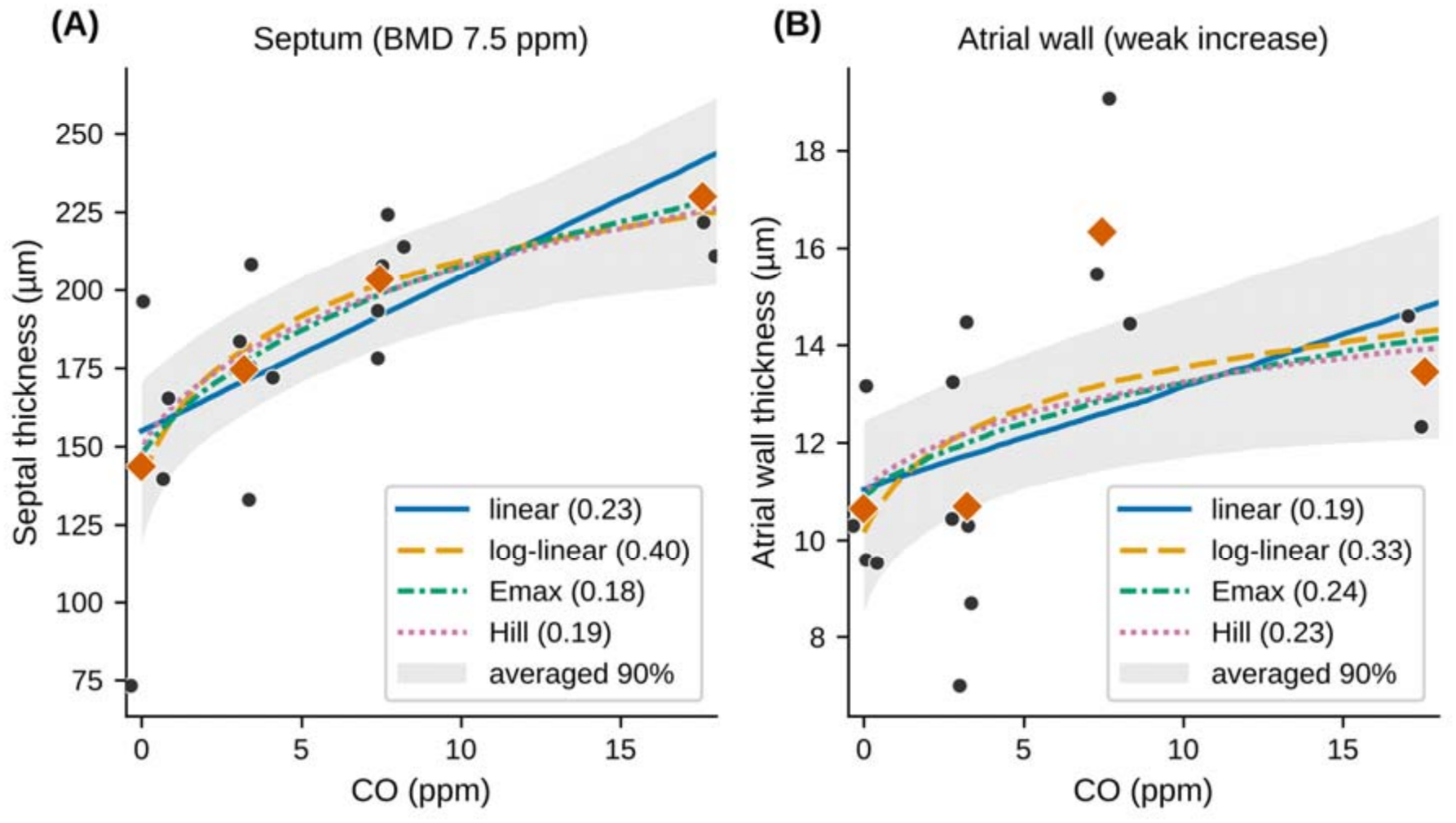
Septum and atrial wall against CO. These endpoints carry no batch labels and no individual CO values, so the individual-embryo thicknesses are modelled on the measured group-mean CO and combined across curve shapes. (A) Septum and (B) atrial wall. Points are individual embryos (spread sideways to separate them), diamonds are the group means, the coloured lines are the candidate shapes with their share of support in parentheses, and the grey band is the combined fit covering the central 90% of plausible values. Septal thickness rises steadily with dose. The atrial-wall response is a weak increase. **Alt text:** left panel, septal thickness increasing with CO; right panel, atrial-wall thickness rising weakly and scattered with CO.

Atrial-wall thickness showed a weak response (**Figure 3B**). The group means are highest in the 9 ppm group and slightly lower at the highest exposure, but a flexible model does not improve on a flat null (a difference of about 0.1 in expected log predictive density), and the posterior probability of a concave interior peak is 0.20. We therefore report the atrial wall as a weak response with no reliable evidence of non-monotonicity, and we do not quote a point of departure for it.

### Heart weight: evidence for non-monotonicity

The original study reported a non-monotonic (U-shaped) heart-weight response but did not model it. Comparing a null, a monotonic decline, a flexible quadratic in log-dose and the competing-process model, the two non-monotonic models together carried about 77% of the PSIS-LOO weight (quadratic 0.48, competing-process 0.29), against 0.13 for the monotonic decline and 0.10 for the null (**Figure 4A**). Conditional on curvature, the response was convex with probability 0.97, with a minimum near 4 to 5 ppm (quadratic estimate 4.6 ppm, 90% interval 2.9 to 9.6), consistent with the dip in the group means at the low and moderate levels.

**Figure 4.**
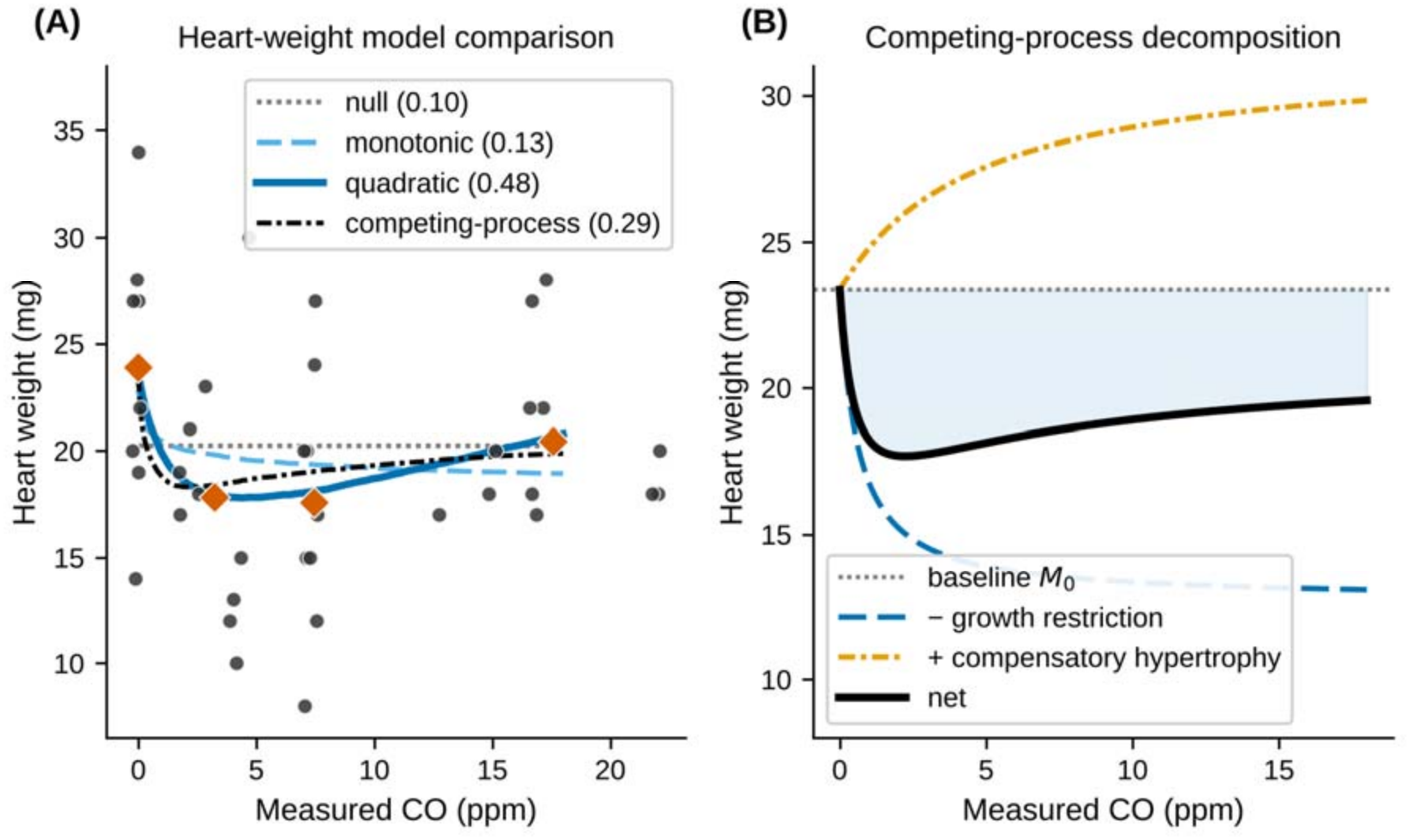
Heart weight against measured CO. (A) Individual eggs (points) and group means (diamonds), with four candidate models fitted: a flat line, a steady decline, a flexible curve, and a mechanistic model in which two opposing effects compete. Line style and colour distinguish the models, each model’s share of support is in the legend, and the best-supported model is drawn boldest. (B) The mechanistic model split into its two opposing parts, a growth-restriction effect and a compensatory-hypertrophy effect, which together produce the U-shaped net response. **Alt text:** left panel, heart weight dipping at low-to-moderate CO and partly recovering at the highest dose; right panel, a decline curve and a recovery curve summing to a U-shaped net curve.

The support is positive but modest. The best model improved on the null by about 2.0 in expected log predictive density, with a standard error of 2.6, and on the monotonic decline by about 1.0 (standard error 1.6), both differences comparable to or below their standard errors, so the data favour a U-shape without compelling it. The partial recovery at the highest exposure is the least well-determined feature. The competing-process decomposition (**Figure 4B**) renders the compensation hypothesis quantitatively, as a growth-restriction term dominant at low and moderate dose plus a compensatory-hypertrophy term that recovers at high dose. Its minimum is weakly identified on four dose levels, so we present it as a mechanistic illustration rather than a fitted result. Normalising heart weight by embryo weight does not change this picture (**Supplementary Table S1**). Refitting the four models to the ratio leaves the quadratic the best-supported shape and slightly strengthens it, its weight rising from 0.48 to 0.66 and the posterior probability of a convex interior minimum from 0.97 to 0.98, so the non-monotonic pattern is not an artefact of body size. Embryo weight itself falls by about 15% at the middle exposures, from 1474 mg in air to 1258 mg near 7.5 ppm, and recovers somewhat at the highest exposure, a growth-restriction signal consistent with the competing-process reading.

### Internal-dose reframing

Applying the Haldane relation, the embryo converts these low ambient exposures into COHb ∼1.6× the adult level at matched exposure, placing the moderate and high conditions at ∼3– 5.5% COHb, in the range seen in smokers and above the 2% ceiling that air-quality guidance is designed to respect (Penney et al., 2010). The ventricular-wall and septal points of departure correspond to about 1.9% and 2.8% embryonic COHb, roughly one to two percentage points above the endogenous baseline (**Figure S1**).

### Mechanistic pipeline

The uptake model gives an equilibration time constant of ∼18 min (5–46 min across plausible blood volume and haemoglobin), far shorter than the timescale over which the chamber concentration varies through incubation, since the exposure control and periodic monitoring hold it steady over hours, so steady state is well justified. Because the internal dose tracks chamber fluctuations, variability in the exposure protocol carries through to it. The coupled pipeline reproduces the endpoint dose-response and predicts the wall-thickness time course (a falsifiable prediction for a staged-harvest experiment), while attributing the observed plateau to saturation of the hypoxic response.

## DISCUSSION

Here we show that the cardiac effects of low-level CO reported in the chick embryo survive a fuller analysis, and we place them on an internal-dose footing. Fitting the whole dose-response for each endpoint, with the batch structure and measured dose modelled explicitly where the data allow, the ventricular wall thickens with CO along a saturating curve whose benchmark dose lies in the low single figures of ppm and is robust to the choice of dose-response shape and of prior. Expressed as an internal dose, that point of departure corresponds to an embryonic COHb only about one percentage point above the endogenous baseline. Heart weight falls and then partially recovers with dose, and a formal comparison finds this non-monotonic pattern better supported than a monotonic decline, although the margin is modest.

### Dose-response shape and non-monotonicity

The ventricular wall and the septum both respond along saturating rather than linear curves, with a steep rise across the lowest exposures that levels towards a plateau, and in both the linear shape is clearly disfavoured. This is the kind of shape that condition-by-condition testing can miss, because comparing each group with control discards information about the form of the curve and the power that form carries. Recovering it depends on fitting the whole dose-response rather than testing doses one at a time. The same point applies more sharply to heart weight. The cellular effects of CO are frequently biphasic, cytoprotective or stimulatory at low concentrations and suppressive at higher ones (Motterlini and Otterbein, 2010; Ryter et al., 2006), so a non-monotonic dose-response is not biologically surprising, and our companion study of human cells likewise finds low-dose effects that a monotonic analysis would miss (Hird et al., 2026). We read the heart-weight result cautiously, since the data favour a U-shape without compelling it. The competing-process model makes the original suggestion of compensation explicit, as a decline from growth restriction that is progressively offset by compensatory wall thickening, and remains a mechanistic illustration rather than a fitted decomposition.

### A hypoxia-driven hypertrophic mechanism

The thickening of the ventricular wall and septum is consistent with a hypertrophic response to CO. Beyond its canonical action through COHb and oxygen delivery, CO engages the haem centre of cytochrome c oxidase and stabilises HIF-1α (Almeida et al., 2015; Chin et al., 2007; Zuckerbraun et al., 2007), and hypoxia acting through HIF-1α is an established driver of cardiomyocyte hypertrophy (Chu et al., 2012). In our minimal pipeline this axis is represented by a single saturating signal, and the plateau in the wall response then reads as saturation of that signal rather than of exposure. We are cautious about the precise molecular route and confident about the phenotype. What the present data establish is a dose-dependent change in cardiac structure, and the pipeline shows that a hypoxia-driven hypertrophic mechanism is sufficient to reproduce the observed dose-response and to predict its time course, a prediction that a staged-harvest experiment could test directly. Separating a direct mitochondrial contribution from a purely COHb-mediated one, as our companion cell study also notes, will require measurements that these data do not contain. A hypertrophic reading has to be reconciled with the developmental hypoxia literature, which at first sight points the other way. Chronic ambient hypoxia in the avian embryo thins the compact myocardium rather than thickening it. Quail embryos held at 16% oxygen develop a thinner compact layer in both ventricles, raise their capillary density, and fail to organise the coronary plexus, dying around embryonic day 9 with signs of heart failure (Nanka et al., 2008).

Three considerations separate that result from ours. First, CO is not equivalent to ambient hypoxia. It stabilises HIF-1α and engages cytochrome c oxidase directly, so it can raise the hypertrophic signal without imposing the same deficit in oxygen delivery (Almeida et al., 2015; Zuckerbraun et al., 2007). Second, the internal doses here are far milder. Our points of departure correspond to embryonic COHb of a few per cent, whereas the hypoxic-thinning phenotype arises at an oxygen tension the embryo does not survive past embryonic day 9. Third, the direction of the CO effect on cardiac mass matches the adult literature. Chronic CO enlarges the heart in adult rats, raising left and right ventricular weight by roughly a fifth at 200 ppm and about 15% COHb (Sørhaug et al., 2006; ATSDR, 2012), an internal dose some five to six times that of the septal point of departure here. The developmental endpoint, the species and the internal dose all differ, so the comparison speaks to plausibility rather than to a threshold, but a thickening response to CO at a low internal dose sits within what is already known rather than against it.

### Internal dose and relevance to low-level exposure

Relating ambient CO to embryonic COHb reframes what counts as a low exposure. Because the embryo equilibrates quickly across the shell and runs at a lower oxygen tension than the adult, it converts a given ambient concentration into a higher COHb. Thus, the moderate and high conditions here fall in the range associated with smoking and above the level that air-quality guidance is designed to keep below. The point of departure for wall thickening sits just above the endogenous baseline. The internal-dose translation itself is standard, the Coburn-Forster-Kane and Haldane relations that CO risk assessment already rests on (Coburn et al., 1965; ATSDR, 2012), and our contribution is to apply it in the embryonic setting so that the point of departure reads in the field’s own biomarker.

Those same assessments characterise CO effects with no-effect and lowest-effect levels rather than benchmark doses, so to our knowledge the values reported here are the first benchmark-dose points of departure for a CO developmental cardiac endpoint. This matters because CO is measurable in pregnant women at everyday exposure levels (Place et al., 2025), and because epidemiological studies associate maternal CO with congenital heart disease at low ambient concentrations (Dadvand et al., 2011; Ritz et al., 2002; Zhang et al., 2016). Our results do not quantify that risk. The exposure is to a single agent in a controlled model, the internal-dose parameters are literature-nominal, and the mapping from a chick embryo to a human conceptus is indirect, so the findings speak to mechanism and plausibility rather than to a threshold for risk. What they add is a controlled demonstration that CO alone, at an internal dose about one percentage point above the endogenous baseline, produces measurable cardiac remodelling, which strengthens the case that the epidemiological associations are not wholly attributable to co-pollutants.

### Limitations

Several limitations qualify these findings. The re-analysis rests on a single dataset with small, uneven samples, and sparse control measurement for some endpoints widens the benchmark-dose intervals. For the ventricular wall and heart weight, dose and batch are partly confounded, as one batch contributed only air controls and another contributed none. The septal and atrial-wall data are weaker still: grouped by exposure, without individual CO values or batch labels, and unmatchable to individual ventricular-wall embryos, so we place them on the measured group-mean CO and cannot adjust for batch. Their benchmark doses are therefore group-level only, with wider uncertainty than the ventricular-wall estimate; the atrial wall in particular remains unresolved. The internal-dose model uses literature-nominal parameters, notably a Haldane constant for chick embryonic haemoglobin borrowed from the human value, and COHb is in any case a surrogate for a mechanism involving non-haemoglobin targets. Finally, the effect-side model is deliberately simple and over-flexible for endpoint-only data, so it encodes a hypothesis and generates predictions rather than fitted parameter values.

### A diffusion-limited-growth account of the wall-thickness plateau

The saturation of the ventricular-wall response invites a mechanistic explanation beyond the saturating signal of the pipeline. At embryonic day 9 the coronary circulation is young: the first vessels appear around Hamburger–Hamilton stage 25 and connect to the aorta only around stage 32, a day or so before the stage sampled here (Sedmera et al., 2000; Vilches-Moure, 2019), so the compact layer is perfused by a still-maturing bed. Oxygen delivery to the wall interior is therefore partly diffusion-dependent, over a distance set by the spacing between perfused vessels, and that distance widens wherever CO-driven growth outpaces the vascular supply. A compact layer approaching 400 µm is already an appreciable fraction of the thickness such a supply can oxygenate, so further thickening brings the interior towards a viability threshold. We take the limiting case in which oxygen reaches the myocytes by diffusion from the luminal surface (the most constrained geometry, and an upper bound on the diffusion distance) and ask how thick a viable wall this allows. A one-dimensional reaction–diffusion model of oxygen across the wall, supplied at the endocardium and consumed by the tissue, captures this, with CO lowering the delivered luminal oxygen. Two opposing effects follow: hypoxia raises the hypertrophic growth signal and thickens the wall, but a thicker, more hypoxic wall cannot keep its core above the viability threshold, so the maximum sustainable thickness falls as CO rises. For luminal oxygen *C*_*l*_ and a viability threshold *C*_*Crit*_, the oxygen at the wall core *C(W)* falls with the square of the wall thickness, following a classical Krogh-type argument (Krogh, 1919),

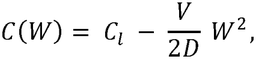

where *D* is the oxygen diffusivity and *V* the volumetric consumption rate. CO acts through the luminal oxygen, which we take to fall linearly with COHb at a rate *β* (Table 1). The wall cannot stay viable beyond the thickness at which the core reaches *C*_*Crit*_, and the realised thickness is the smaller of the hypertrophic target and this diffusion-limited maximum. With illustrative parameters, this reproduces the observed pattern (**Figure 5A**). Wall thickness rises steeply across the lowest exposures, where growth is the limiting factor, and then levels off as the diffusion limit takes over at the higher exposures, giving the plateau seen in the data without any shape being imposed.

**Figure 5.**
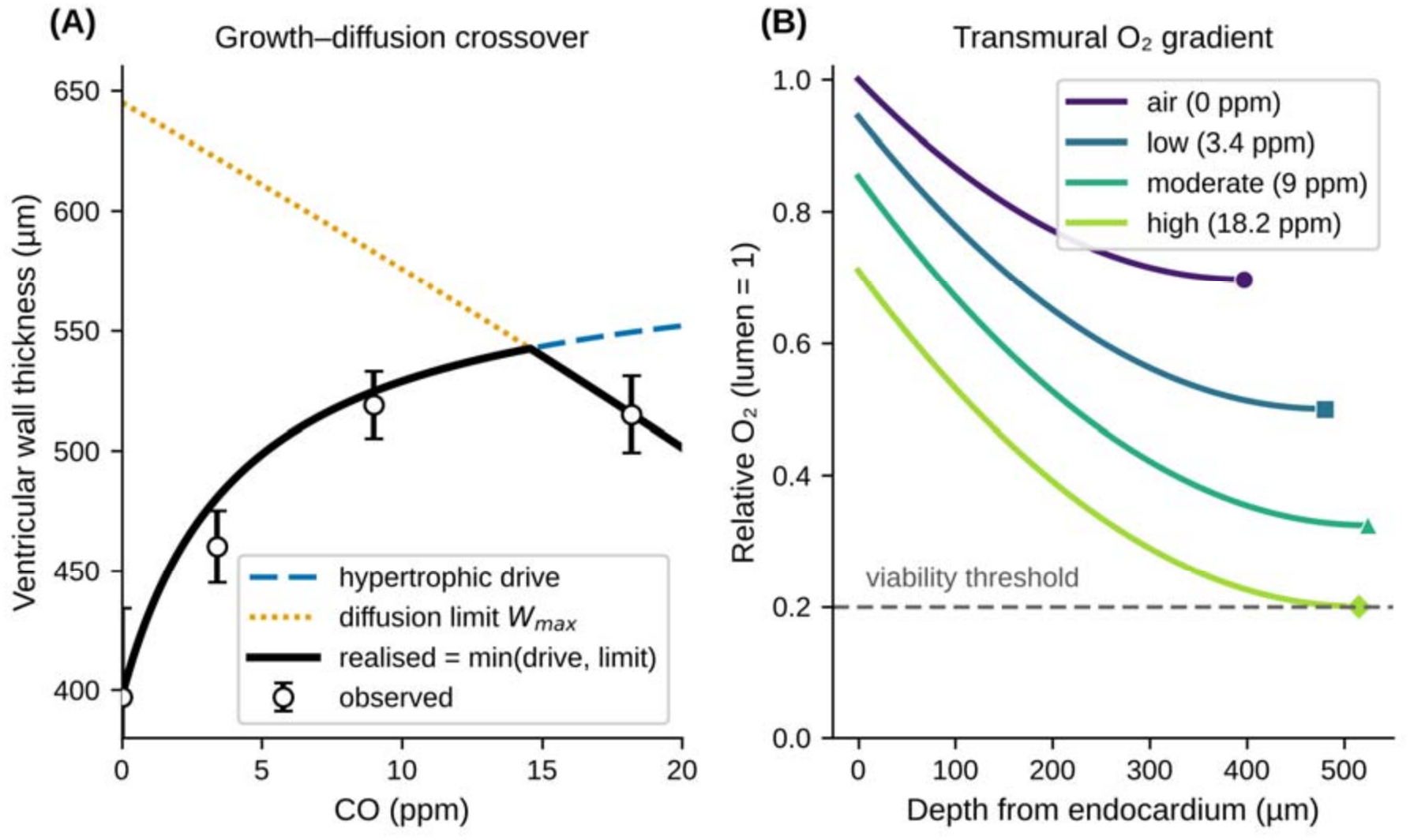
Diffusion-limited growth of the embryonic ventricular wall. (A) Predicted wall thickness as the smaller of two limits, the growth the hypoxia signal drives and the maximum a diffusing oxygen supply can sustain, shown against the observed group means. The plateau appears where the two limits cross. (B) Modelled oxygen profile across the wall, from the blood supply at the inner surface to the outer surface, for each exposure (colour and marker show the dose). The dashed line marks the oxygen level needed to keep tissue viable, and the core oxygen falls as the wall thickens, reaching that level at the highest exposure. The parameters are illustrative rather than fitted, so the curves are a qualitative account of the mechanism and not a calibrated fit. Parameter values are listed in Table 1. The lumped Krogh coefficient is the only combination of the oxygen diffusivity and the consumption rate that the reduced model identifies, and it gives a maximum sustainable thickness of about 650 µm at zero CO. **Alt text:** left panel, a rising drive curve and a falling diffusion-limit curve whose lower envelope reproduces the observed thickness plateau; right panel, oxygen falling across the wall with the most-exposed core at the viability threshold.

The model also makes a spatial prediction that the present data cannot address. Placing the core of the most exposed walls at the viability threshold implies a steep transmural oxygen gradient at the highest exposures, with subepicardial hypoxia and a thin viable compact layer (**Figure 5B**). This is testable by HIF or other hypoxia staining, or by measuring viable compact-layer thickness in the existing sections, and it separates this account from the signalling-saturation reading above: saturation predicts a roughly uniform transmural response, a diffusion limit a gradient. We present the model as illustrative; its parameters are not fitted, and its value lies in the mechanism it proposes and the prediction it generates. The same diffusion limit may also bear on the non-monotonic heart weight, through loss of a non-viable core at the highest exposures, though we do not pursue that here.

### Towards a spatial, mechanistic account of cardiac remodelling

The diffusion-limited model of the previous section couples transport to growth in reduced form, representing wall growth phenomenologically, by design, through a single lumped growth rate driven by the hypoxic signal. The natural next step is to replace that lumped term with a spatially resolved model of the myocardial wall, in which the growth of individual cardiomyocytes, driven by the local internal-dose and hypoxic-signalling fields, produces the tissue-scale thickening that the histology records. The pharmacokinetic front-end and hypoxic-signalling module developed here would supply the cell-level input, and the coupled uptake model the internal dose, extending the present zero-dimensional pipeline to one that predicts wall thickness together with where remodelling occurs across the developing heart. A spatial account also calls for spatial data. The histological endpoints re-analysed here are two-dimensional thicknesses measured in a defined plane, which is the quantity the diffusion-limited argument needs, since the distance that sets the viable thickness is transmural. They say little about how remodelling is distributed through the heart. Three-dimensional imaging such as micro-computed tomography measures ventricular myocardial and luminal volumes directly, and so captures chamber-level growth and lumen geometry that a section thickness cannot resolve. The two measurements answer different questions rather than competing, and each has limits. Section thickness depends on the plane and orientation of sectioning and samples only the region sectioned, whereas volumetric imaging integrates over the whole chamber but resolves the compact layer less finely. Pairing them would test the present model directly, because the diffusion-limited account predicts that thickness plateaus while exposure continues to rise. Volumetric imaging at staged timepoints and across a wider exposure range would show whether myocardial volume keeps changing once thickness has saturated, and whether the predicted non-viable core appears.

Framed for regulatory toxicology, the result is a quantitative adverse outcome pathway anchored on internal dose (Ankley et al., 2010): a COHb-based account running from exposure to cardiac phenotype that could support cross-species extrapolation and quantitative risk assessment. The present study is a deliberately modest first step; the hierarchical dose-response and internal-dose analyses stand on their own, and the coupled pipeline provides the scaffold for such a programme.

## CONCLUSIONS

Low-level CO exposure produces dose-dependent cardiac remodelling in the chick embryo, with internal-dose points of departure only marginally above endogenous COHb, and apparently the first benchmark doses for a CO developmental cardiac endpoint. The main contribution, however, is mechanistic. A diffusion-limited-growth account reproduces the wall-thickness plateau and yields a testable spatial prediction, and the exposure-to-effect pipeline carrying it lays groundwork for a multiscale model of CO-perturbed cardiac morphogenesis.

## ACKNOWLEDGEMENTS

The authors thank Marysia Placzek for her generous support of the original study team. Generative AI (Anthropic’s Claude) was used to assist with editing the manuscript text and with writing and documenting the statistical analysis code. All AI-assisted text and code were reviewed, verified and edited by the authors, who take full responsibility for the content and conclusions of the work.

## ETHICS APPROVAL

This work is a re-analysis of existing data from Matias *et al*. (2024) and involved no new experimental work. In the original study, chick embryos were incubated *in ovo* to embryonic day 9, before the stage at which chick embryos are regulated as protected animals, and the experiments were conducted in accordance with relevant regulatory standards. Because the present work re-analyses already published data and generates no new animal data, it required no additional ethical approval, and the ethical oversight of the original experiments is reported by Matias et al. (2024).

## DATA AVAILABILITY

The analysis code and derived data underlying this article will be made available on GitHub at https://github.com/AlexFletcher/durrans_2026_cardiac. The individual-embryo measurements underlying this re-analysis were obtained from the authors of the original study (Matias et al., 2024) with their permission.

## CREDIT AUTHORSHIP CONTRIBUTION STATEMENT

**Josh Durrans:** Conceptualization, Data Curation, Writing – Original Draft. **Filipa Matias:** Data Curation, Writing – Original Draft. **Alexander G. Fletcher:** Conceptualization, Methodology, Software, Formal analysis, Data Curation, Visualization, Writing – Original Draft, Supervision. **Mari Herigstad:** Conceptualization, Data Curation, Writing – Original Draft, Supervision, Project administration, Funding acquisition.

## Supplementary figures

**Figure S1.**
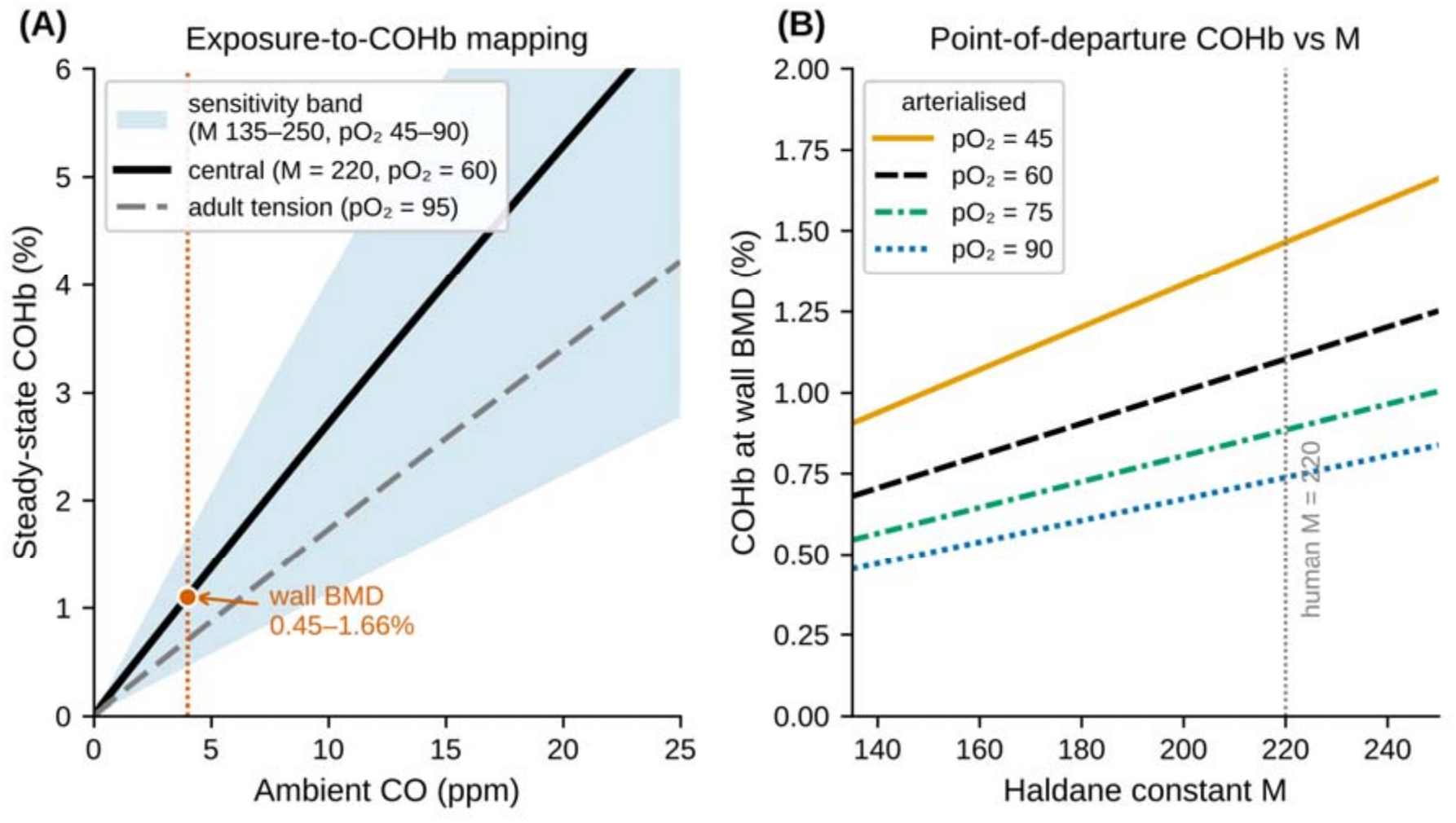
Sensitivity of the internal-dose translation to the haemoglobin parameters. The steady-state carboxyhaemoglobin (COHb) level depends on two numbers that are not measured for the chick embryo: the Haldane constant M, which sets how strongly haemoglobin prefers carbon monoxide over oxygen, and the arterialised oxygen tension. (A) COHb against ambient carbon monoxide. The solid line is the central mapping, with the human Haldane constant (M = 220) and an embryonic oxygen tension of 60 mmHg. The shaded band spans M from 135 to 250, the range reported across vertebrates, and oxygen tension from 45 to 90 mmHg. The dashed line uses the adult oxygen tension of 95 mmHg for comparison. The marker shows the ventricular-wall benchmark dose, which maps to a COHb level of 0.45 to 1.66 percentage points across the band. (B) COHb at the ventricular-wall benchmark dose as the Haldane constant varies, for four values of the arterialised oxygen tension. The point of departure stays below about 1.7 percentage points throughout, so the internal-dose figure is not sensitive to the uncertain haemoglobin parameters. **Alt text:** left panel, carboxyhaemoglobin rising with carbon monoxide as a central line inside a shaded uncertainty band, with the ventricular-wall benchmark dose marked low on the curve and an adult-tension line below; right panel, carboxyhaemoglobin at that benchmark dose rising gently with the Haldane constant along four near-parallel lines, one for each oxygen tension.

## Supplementary tables

**Table S1.** Model-averaging weights for the four heart-weight models, on absolute and body-size-normalised scales. Weights are PSIS-LOO pseudo-BMA, fitted to absolute heart weight (**Figure 4**) and to heart weight normalised by embryo weight. The quadratic (U-shaped) model remains best supported after normalisation, so the non-monotonic response is not an artefact of body-size change. Posterior probability of a convex response with an interior minimum: 0.97 (absolute), 0.98 (normalised). Group-mean embryo weight was 1474, 1354, 1258 and 1324 mg at air, 3, 9 and 18 ppm, a reduction of about 15% at the middle exposures with partial recovery at the highest.

| **Model** | **Absolute heart weight** | **Heart weight / embryo weight** |
|---|---|---|
| null | 0.10 | 0.10 |
| monotonic | 0.13 | 0.05 |
| quadratic (U-shape) | 0.48 | 0.66 |
| competing-process | 0.29 | 0.19 |

